# Conserved DNA Motifs Capable of Forming G-quadruplexes in Bacteria of the *Enterobacteriaceae* Family

**DOI:** 10.64898/2026.11.30.770130

**Authors:** Iuliia Iakushkina, Liudmila Nikiforova, Igor Ivanov, Elena Kubareva, Alexander Arutyunyan, Sergey Oreshkov, Andrey Aralov, Mayya Monakhova

**Author notes:** Correspondence (Mayya Monakhova).

## Abstract

**Background:** Antibiotic resistance among pathogenic bacteria, particularly members of the family *Enterobacteriaceae,* represents a major public health concern. G-quadruplexes (G4s) are non-canonical DNA structures that may regulate transcription and other genome-associated processes. However, the distribution and functional properties of conserved G4-forming sequences in *Enterobacter* remain insufficiently characterized.

**Methods:** Conserved motifs were identified using nBMST and Clustal Omega. G4 formation and thermal stability in vitro were investigated using circular dichroism spectroscopy and NMR. The effects of introducing G4-prone sequences on gene expression were assessed using a dual-reporter assay in *Escherichia coli*. The potential effects of G4 formation in the presence of TMPyP4 on messenger RNA (mRNA) synthesis were examined by quantitative reverse transcription polymerase chain reaction.

**Results:** Analysis of 2,109 predicted G4 sequences revealed that approximately 68% matched the consensus motif 5’-GGGAGAGGGNNNGGGTGAGGG-3’, characterized by three-nucleotide loops. The two most abundant variants, PQS1 and PQS2, were selected for further characterization. These motifs were particularly prevalent in *Enterobacter* genomes and predominantly located in intergenic regions or immediately upstream of genes, suggesting potential regulatory functions. Circular dichroism spectroscopy and nuclear magnetic resonance confirmed that both sequences formed G4 structures with multiple conformations. Cellular experiments provided additional evidence of G4 formation by PQS2. Furthermore, experiments involving TMPyP4 demonstrated an effect on mRNA synthesis from genes associated with environmental responses.

**Conclusions:** Conserved G4-forming sequences are prevalent in *Enterobacter* genomes and can adopt G4 structures under experimental conditions. Their genomic distribution and the observed effects associated with TMPyP4 suggest potential roles in transcriptional regulation and bacterial environmental responses. These findings provide a basis for further investigation of G4-mediated gene regulation and its potential relevance to antimicrobial strategies.

## 1. Introduction

Antibiotic resistance in pathogenic bacteria is one of the most significant problems in modern medicine. The World Health Organization has been discussing this problem since 2017. Of particular importance are bacteria from the *Enterobacteriaceae* family, among which there are pathogens causing severe infectious diseases, including urinary tract infections, respiratory infections, and hospital-acquired infections. The spread of strains resistant to *β*-lactam antibiotics, including carbapenems, significantly limits antibacterial therapy options and necessitates the search for new molecular targets and alternative approaches to controlling bacterial infections [1, 2].

The development and implementation of new antibiotics is a long-term process, while pathogens adapt to stressful conditions at a much faster rate. New *β*-lactam antibiotics are being developed to combat bacterial antibiotic resistance, strategies using endolysins, enzymes of bacteriophages, are being applied, and the antibacterial activity of nonspecific peptides and protein factors in mammals is being studied [3]. A promising direction is to target the regulatory mechanisms that determine the expression of genes involved in bacteria adaptation to changing environmental conditions and the antibacterial drugs action. One of the potential regulatory elements may be non-canonical DNA structures — G-quadruplexes (G4s), which form within G-rich sequences. G4s are widely represented in bacterial genomes [4, 5]. They are believed to be capable of participating in the regulation of transcription, replication, translation, recombination, and DNA repair [6]. At the same time, the G4 functional role in bacteria has been studied in much less detail than in eukaryotic systems, where these structures are actively investigated as targets for low-molecular ligands in antitumor therapy [7].

The conserved G4-forming sequences that are preserved in the genomes of related bacteria are of particular interest. Their conservation may indicate the functional significance of such structures and, at the same time, provide the possibility for developing approaches aimed at regulating gene expression in several closely related species. Previously, conserved G4 motifs were identified in the genome of *Escherichia coli* (*E. coli*). They are located mainly in intergenic regions and potentially associated with the regulation of genes involved in the cellular stress response. However, the prevalence of such sequences among other members of *Enterobacteriaceae* and their structural properties remain insufficiently studied.

Our study presents the results of a search for G4s in the reference genomes of pathogenic enterobacteria. Using *E. coli* as an example, we demonstrated the regulatory role of G4s in the expression of genes potentially involved in the development of adaptive mechanisms in bacteria. We showed that both identified conserved G-rich sequences, PQS1 and PQS2, are capable of forming G4s in vitro, with the data supporting the formation of G4 by PQS2 under cellular conditions in the plasmid model.

## 2. Materials and Methods

### 2.1 Oligonucleotides and plasmid DNA constructs

Oligodeoxyribonucleotides (Table 1, Supplementary Table 1) were synthesized using a standard phosphoramidite technique and purified by polyacrylamide gel electrophoresis (Evrogen, Russia). Prior to experiments, oligonucleotides were additionally precipitated in ethanol according to the standard technique [8]. The concentration was determined using a NanoDrop ND-1000 spectrophotometer (Thermo Fisher Scientific, USA). Molar extinction coefficients for oligonucleotides were calculated using the online service OligoAnalyzerTM Tool (https://www.idtdna.com/calc/analyzer).

**Table 1.**
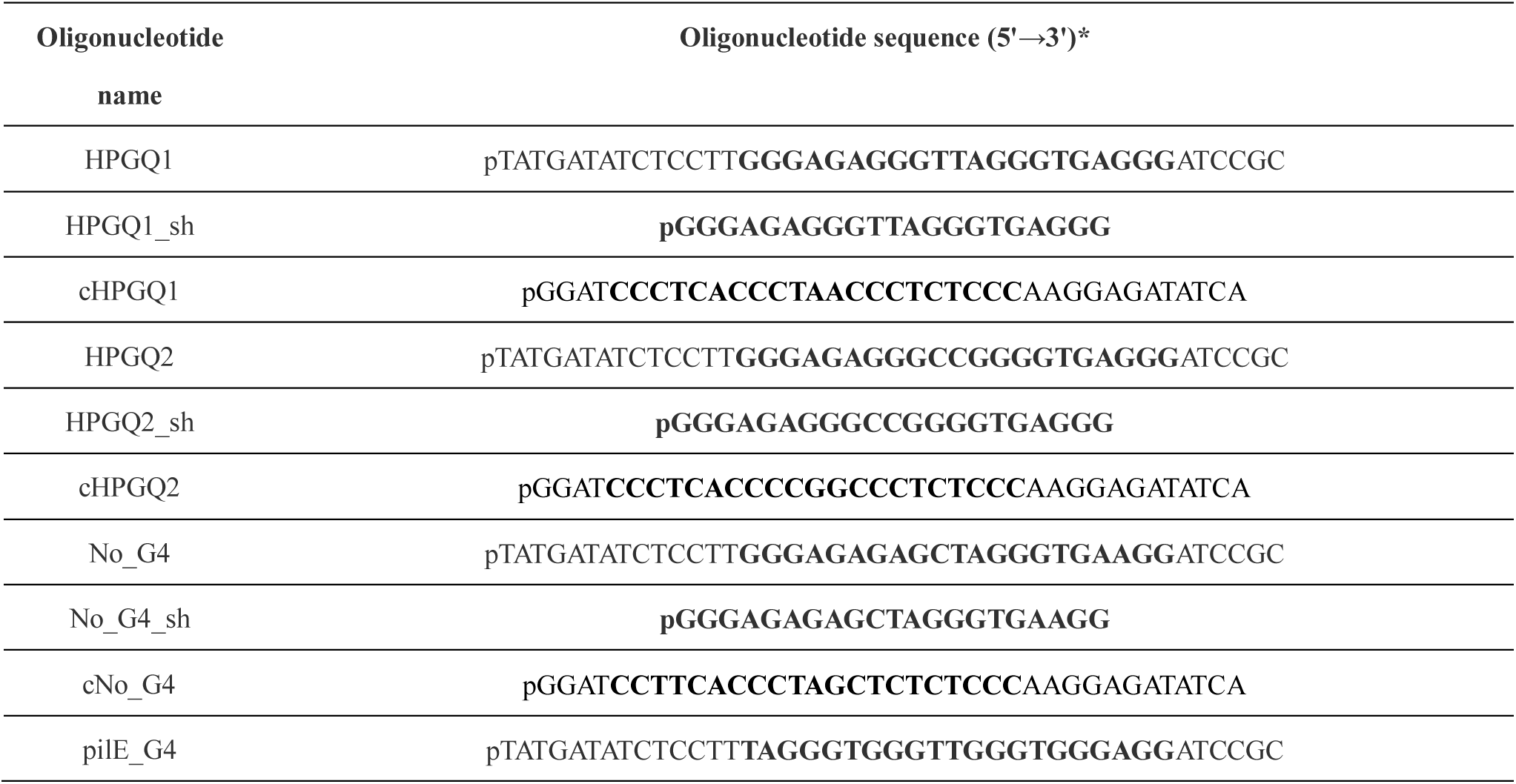
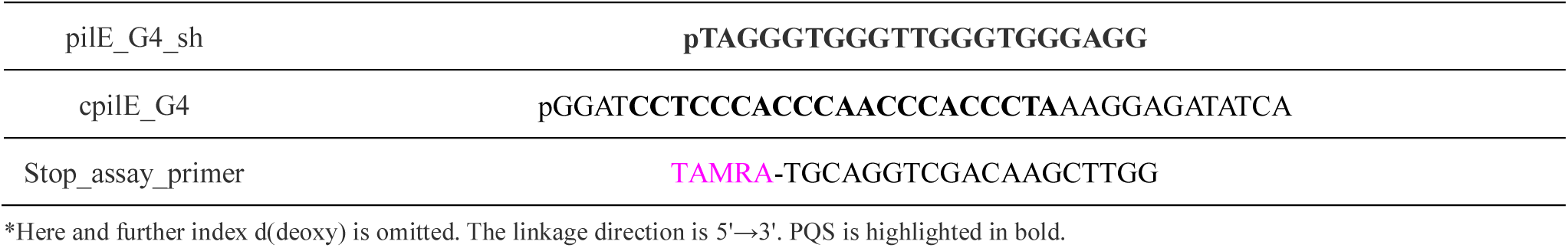
The sequences of oligodeoxyribonucleotides used in the study.

Oligonucleotides used for circular dichroism (CD), nuclear magnetic resonance (NMR) experiments, and plasmid construction are listed in Table 1, while primers used for quantitative reverse transcription polymerase chain reaction (RT-qPCR) are presented in Supplementary Table 1.

To obtain reporter constructs, 37-base pair (bp) DNA duplexes were cloned into the 5’-untranslated region (5’-UTR) of the *Cerulean* gene within the pRFPCER plasmid via restriction digestion and ligation at the *SacII* and *NdeI* endonuclease sites (Table 2).

**Table 2.**
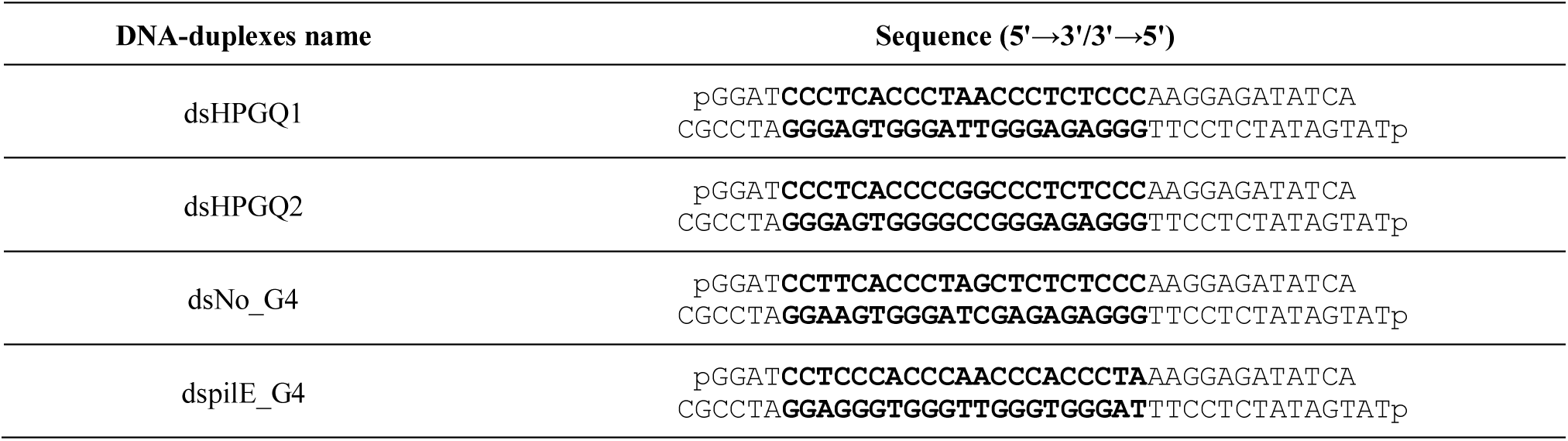
DNA duplexes used to obtain reporter constructs.

A pRFPCER plasmid with a size of 3796 bp was kindly provided by Dr. I.A. Osterman (Faculty of Chemistry, Lomonosov Moscow State University). It has been successfully used for analysis of low-molecular antibacterial compounds action mechanisms [9–11]. In the initial pRFPCER, the ampicillin resistance gene was replaced with the kanamycin resistance gene using the standard protocol and a NEBuilder® HiFi DNA Assembly kit (New England BioLabs, USA).

Using the duplexes (Table 2) and the pRFPCER plasmid, constructs pHPGQ1, pHPGQ2, pNo_G4, pPilE_G4 have been obtained according to the technique described in the previous study [12].

For cellular experiments *E. coli* JW 5503 strain, a *tolC* knockout strain from the Keio collection [13], which was provided by Prof. Petr Sergiev, was used.

### 2.2 Bioinformatic analysis of PQS in the genomes of selected Enterobacteriaceae

For searching DNA motifs capable of forming G4 (potential G-quadruplex-forming sequences, PQS) in bacterial genomes, we used the nBMST online server (https://nonb-abcc.ncifcrf.gov/apps/nBMST/default/). This program searches for G-tracts (regions containing from 3 to 7 consecutive G residues) in a DNA sequence. The program output consists of a list of sequences containing 4 or more G-tracts, and these must be separated by spacers 1 to 7 nucleotide residues (nt) long. For bioinformatic analysis, reference bacterial genomes (if available) were used from the NCBI database (https://www.ncbi.nlm.nih.gov/datasets/genome).

Using the online program Clustal Omega (https://www.ebi.ac.uk/jdispatcher/msa/clustalo?stype=dna), multiple alignments of predicted PQS were obtained; the alignments were analyzed using the Jalview program. To correct the alignments, the Muscle algorithm (https://www.ebi.ac.uk/jdispatcher/msa/muscle) was used in parallel.

To check whether oligonucleotides could fold into other structures than G4, we used RNAFold with DNA parameters (https://rna.tbi.univie.ac.at/cgi-bin/RNAWebSuite/RNAfold.cgi) and OligoAnalyzer (https://www.idtdna.com/calc/analyzer).

### 2.3 CD-Spectroscopy and Thermal Melting Analysis

For circular dichroism spectroscopy analysis, 1 mL oligonucleotides samples with an absorbance of 0.5 – 0.6 were prepared (HPGQ1, HPGQ2, No_G4, pilE_G4, Table 1). The samples were incubated at 95 °C for 15 min in an 8 mM potassium phosphate buffer (5.7 mM K2HPO4, 2.2 mM KH2PO4, pH 7.1) supplemented with 100 mM KCl, and subsequently cooled gradually to room temperature over 16–18 h.

CD spectra were recorded using a Chirascan spectrophotometer (Applied Photophysics Ltd., UK) equipped with a 1 cm optical path length quartz cuvette (Hellma Analytics, Germany). Measurements were performed across a temperature range of 20 to 85°C in 5°C increments, maintaining an average heating rate of 1°C/min. Spectra were acquired between 220 and 340 nm at a scanning speed of 30 nm/min and a signal averaging time of 2 s under a continuous flow of dry nitrogen.

The resulting spectra were smoothed using the Savitzky–Golay filter. The melting temperature (*T_m_*) was determined as the temperature at which 50% of the oligonucleotide sample was denatured. Experimental errors for *T_m_* were calculated using the standard deviations provided by the thermoregulator.

### 2.4 NMR Analysis of G4 Assembly and Polymorphism

NMR spectroscopy was performed on the samples containing 150–200 μM unlabeled single-stranded DNA oligonucleotide (HPGQ1_sh, HPGQ20_sh, No_G4_sh, pilE_G4_sh, Table 1) in potassium-phosphate buffer (100 mM KCl, 8 mM K-phosphate, pH 7.1) supplemented with 5% (v/v) D₂O. The G4-flanking sequences necessary for further cloning were removed in order to eliminate their possible influence on the NMR signal. Prior to analysis, samples were thermally annealed by incubation at 95°C for 10 min, followed by gradual cooling to room temperature overnight. One-dimensional (1D) ¹H NMR spectra were recorded at 37°C on a Bruker Avance 700 MHz spectrometer equipped with a room-temperature probe. Water suppression was achieved using an excitation sculpting scheme (Bruker pulse program *zgesgp*). Data were acquired using a spectral width of 14.1 kHz, a recycle delay of 1.0 s, 32,768 complex data points, and 1,600 accumulated scans per free induction decay (FID).

### 2.5 Evaluation of G4 Formation via Polymerase Stop Assay

For the polymerase stop assay, a 10 µL polymerase chain reaction (PCR) mixture was prepared for each construct (pHPGQ1, pHPGQ2, pNo_G4, pPilE_G4). The reaction contained 1×*Taq*-polymerase buffer with 50 mM KCl (Thermo Fisher Scientific), 0.2 mM of each dNTP, 4 mM MgCl_2_, 0.5 U of *Taq*-polymerase (Thermo Fisher Scientific), 1 µM Stop_assay_primer, and 50 ng of plasmid DNA template. To promote G4 formation, the final KCl concentration was adjusted to 100 mM. Amplification was performed using the following program: initial denaturation at 95°C for 3 min, followed by 34 cycles of denaturation at 95°C for 30 s and combined annealing/extension at 60°C for 1 min, with a final extension at 72°C for 3 min. The resulting extension products were resolved by electrophoresis on a 10% polyacrylamide gel containing 7 M urea in 1×TBE buffer. Fluorescently labeled DNA bands were visualized using a Typhoon FLA 9500 imager (GE Healthcare Bio-Sciences AB, Japan).

### 2.6 Gene Reporter Assay

Relative fluorescence Cerulean/RFP (red fluorescent protein) of cells *E. coli* JW5503 with reporter constructs pHPGQ1, pHPGQ2, pNo_G4, pPilE_G4 were estimated according to the technique described in the previous study [12, 14]. *E. coli* cells in 96-well plates were incubated at 37°C for 24 h with continuous shaking at 220 rpm. Following incubation, the cells were harvested by centrifugation at 4200 rpm and 4°C (Eppendorf, Germany), washed with 0.9% NaCl, and resuspended. The fluorescence intensities of Cerulean (λ_ex_/λ_em_ = 430/491 nm) and RFP (λ_ex_/λ_em_ = 545/595 nm) were measured using a Synergy H1 plate reader (BioTek Instruments/Agilent, USA). To assess expression levels, the relative fluorescence was calculated as the ratio of Cerulean fluorescence intensity to that of RFP. All measurements were performed in five technical replicates per reporter construct.

### 2.7 RNA Isolation, Reverse Transcription, and RT-qPCR

The genes for RT-qPCR on RNA from *E. coli* JW5503 cells were selected from the NCBI sequence database (https://ncbi.nlm.nih.gov/nuccore). The genes closest to the identified PQS were selected. The selected genes are presented in Table 3. Positions of these genes with corresponding PQSs are demonstrated in Supplementary Table 2.

**Table 3.** The analyzed bacterial species, their genome numbers and the characteristics of the identified PQS.

| **The bacterium** | **Genome number (reference, if available)** | **GC, %** | **The total number of PQS** | **Number of PQS1** | **Number of PQS2** |
|---|---|---|---|---|---|
| **Bacteria of genus *Enterobacter*:** |  |  |  |  |  |
| *Enterobacter hormaechei* | ASM1904824v1 | 55 | 242 | 59 | 52 |
| *Enterobacter cloacae* | AI2999v1_cpp | 55 | 255 | 54 | 45 |
| *Enterobacter asburiae* | ASM703580v1 | 56 | 289 | 67 | 61 |
| *Enterobacter kobei* | ASM2302312v1 | 55 | 174 | 23 | 28 |
| *Enterobacter chuandaensis* | ASM3971897v1 | 55.5 | 210 | 40 | 28 |
| *Enterobacter sichuanensis* | ASM903624v1 | 55.5 | 221 | 43 | 31 |
| *Enterobacter pasteurii* | ASM1493072v1 | 56.5 | 279 | 64 | 48 |
| *Enterobacter bugandensis* | EB-247 | 56 | 164 | 17 | 22 |
| *Enterobacter adelaidei* | UNISA_Eadel_1.0 | 53 | 105 | 12 | 9 |
| *Enterobacter dykesii* | ASM836462v2 | 56 | 170 | 29 | 19 |
| **Other bacteria of family *Enterobacteriaceae :*** |  |  |  |  |  |
| *Klebsiella pneumoniae* | ASM24018v2 | 57 | 101 | 1 | 1 |
| *Raoultella terrigena (*previously *Klebsiella terrigena)* | ASM1202965v1 | 57.5 | 97 | 0 | 0 |
| *Klebsiella oxytoca* | 45889_C01 | 55 | 63 | 2 | 1 |
| *Klebsiella aerogenes* | ASM1904812v1 | 55 | 35 | 1 | 2 |
| *Escherichia coli O157:H7 str. Sakai* | ASM886v2 | 50.5 | 56 | 13 | 1 |
| *Escherichia fergusonii* | ASM2009747v1 | 50 | 16 | 1 | 0 |
| *Salmonella enterica* | ASM694v2 | 52 | 32 | 0 | 0 |
| *Shigella sonnei* | ASM295039v1 | 51 | 54 | 15 | 2 |
| *Shigella flexneri 2a str. 301* | ASM692v2 | 50.5 | 48 | 18 | 1 |
| *Citrobacter freundii* | MSB1_1H | 51.5 | 36 | 0 | 0 |
| *Cedecea neteri* | ASM239344v1 | 54 | 163 | 40 | 30 |
| *Escherichia coli K-12* | W3110 | 51 | 53 | 13 | 5 |
| **The other bacteria of order *Enterobacterales:*** |  |  |  |  |  |
| *Yersinia ruckeri* | ASM1749868v1 | 47.5 | 21 | 0 | 0 |
| *Pantoea agglomerans* | ASM1904838v1 | 55 | 41 | 0 | 0 |
| *Erwinia persicina* | ASM1984409v1 | 55.5 | 95 | 0 | 0 |
| *Morganella morganii* | ASM609445v1 | 51 | 43 | 0 | 0 |
| *Providencia rustigiani* | 52579_F01 | 41,5 | 9 | 0 | 0 |
| *Proteus mirabilis* | ASM6996v1 | 39 | 7 | 0 | 0 |
| *Edwardsiella ictaluri* | ASM307499v2 | 57.5 | 161 | 0 | 0 |
| *Hafnia alvei* | ASM1161710v1 | 48.5 | 74 | 0 | 0 |

For RT-qPCR, total cellular RNA was isolated using the ExtractRNA reagent (Evrogen, Russia) following the manufacturer’s protocol. The concentration of the extracted RNA was then determined spectrophotometrically.

RNA treatment and PCR have been conducted according to the technique described in our previous study [12]. Bio-Rad CFX96 Touch Data analysis was carried out using Microsoft Excel, and statistically significant differences in mRNA expression levels among the genetic constructs were evaluated using one-way ANOVA. Primer sequences are detailed in Supplementary Table 1.

## 3. Results

### 3.1 Genomic PQS in the representatives of the Enterobacter genus

The genus *Enterobacter* comprises numerous opportunistic pathogens that represent a leading cause of nosocomial infections worldwide [15–18]. In this study, 10 pathogenic *Enterobacter* representatives were initially selected, and potential PQS within their reference genomes were predicted using the nBMST web server (Table 3). Subsequent multiple sequence alignment of the 2,109 identified PQS across these 10 genomes was performed using Clustal Omega.

Sequence analysis of the alignment revealed a high prevalence of PQS containing trinucleotide loops within the genus *Enterobacter*. The most frequent motifs identified were GGGAGAGGGTTAGGGTGAGGG (designated as the PQS1 motif) and GGGAGAGGGCCGGGGTGAGGG (designated as the PQS2 motif); their occurrence frequencies alongside alternative motifs are detailed in Table 4

**Table 4.**
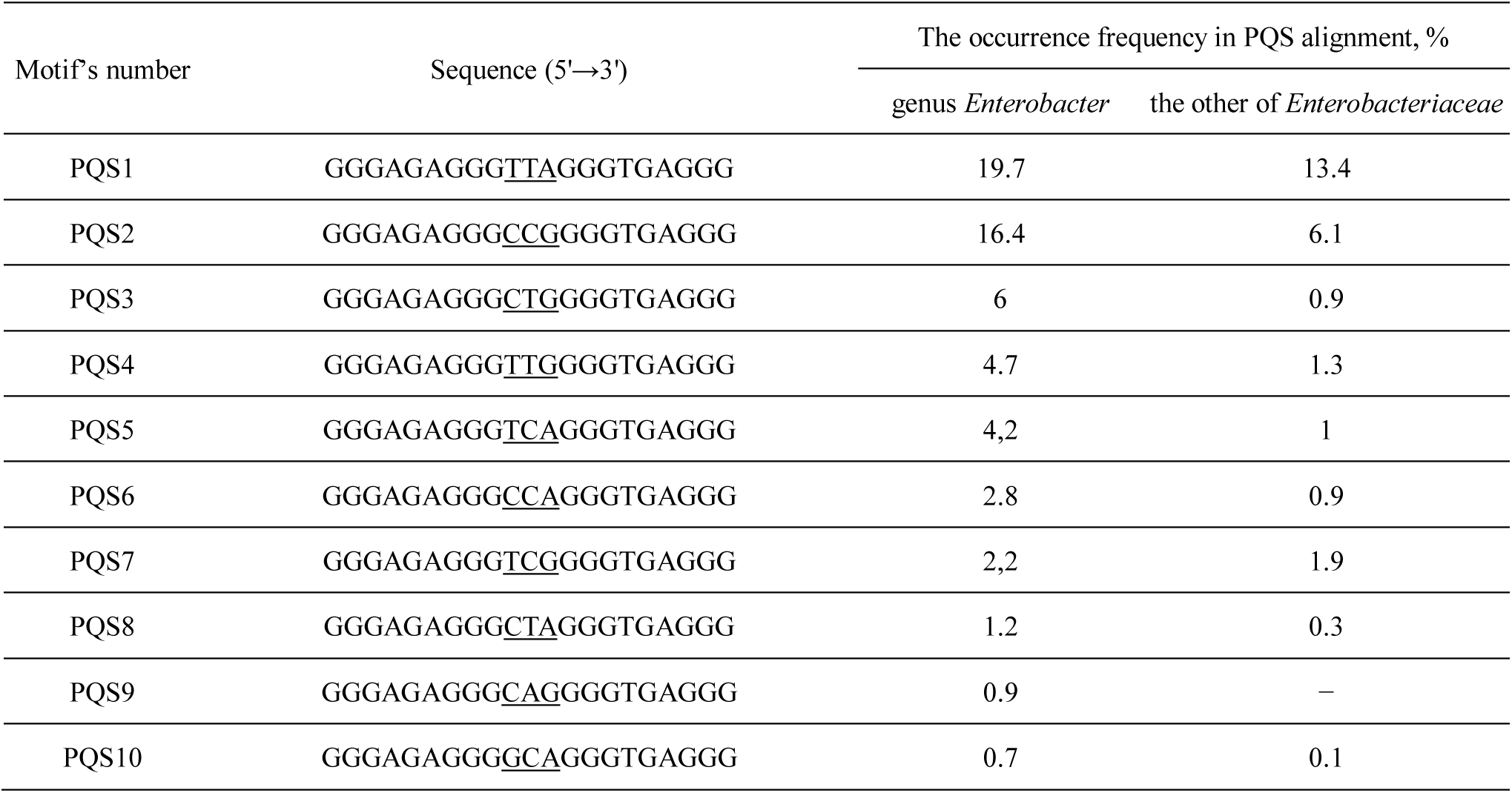
The occurrence frequency of various PQS in bacteria of the genus *Enterobacter* and bacteria of the family *Enterobacteriaceae* that do not belong to the genus *Enterobacter*.

Approximately 68% of the analyzed PQS conformed to a distinct consensus sequence, GGGAGAGGGNNNGGGTGAGGG, characterized by uniform trinucleotide loops. Within this consensus structure, the first and third loops were highly conserved, carrying the trinucleotides AGA and TGA, respectively, whereas the second loop exhibited sequence variability (NNN). The remaining 32% of the dataset (684 motifs) displayed structural variations, with differing loop lengths and sequences that deviated from this consensus profile. Based on these findings, the two most abundant motifs, PQS1 and PQS2, were selected for further experimental validation.

### 3.2 Genomic PQS in representatives of the family Enterobacteriaceae

The genus *Enterobacter* belongs to the family *Enterobacteriaceae* within the order *Enterobacterales*. In the second phase of this study, PQS were analyzed across 11 additional pathogenic, *β*-lactamase-producing *Enterobacteriaceae* species outside the genus *Enterobacter*. This cohort of *Enterobacteriaceae* was selected based on previously published literature [19–23]

Multiple sequence alignment of the 701 identified PQS was performed using the Clustal Omega web server. The resulting alignment revealed that approximately 29% of the predicted PQS (202 sequences) conformed to the typical consensus sequence GGGAGAGGGNNNGGGTGAGGG, which features uniform trinucleotide loops between the second and third G-tracts (Table 4). Notably, the prevalence of this specific consensus motif among these broader *Enterobacteriaceae* species was significantly lower than that observed within the genus *Enterobacter*.

Interestingly, PQS including the PQS1 and PQS2 motifs were also predicted in the non-pathogenic *E. coli* strain K-12 W3110. This indicates that these motifs are widely distributed across the *Enterobacteriaceae* family, spanning both pathogenic and non-pathogenic microorganisms. Consequently, these findings justified the selection of *E. coli* K-12 W3110 as a surrogate model system to evaluate the impact of G4-stabilizing ligands on gene expression and cellular viability.

### 3.3 Genomic PQS in representatives of the order Enterobacterales

The family *Enterobacteriaceae*, alongside several related taxonomic groups, belongs to the order *Enterobacterales*, which encompasses numerous opportunistic pathogens exhibiting resistance to β-lactam antibiotics [19]. To determine the evolutionary conservation of the PQS1 and PQS2 motifs beyond this family, we evaluated their presence across other families within the order *Enterobacterales*.

Although PQS were identified across various taxa within the order *Enterobacterales* (Table 3), neither the PQS1 nor the PQS2 conserved motif was detected in any of the external families evaluated. Taken together, these findings demonstrate that the PQS1 and PQS2 motifs are uniquely conserved within the family *Enterobacteriaceae*.

### 3.4 PQS occurrence in E. coli genome

Using *E. coli* as a model organism, we determined that approximately 45% of the predicted motifs are located within gene regions, whereas roughly 38% are positioned upstream of the genes (specifically within 50–200 bp of the translation start site), and about 17% reside downstream. These distribution patterns align with the previous findings regarding the genomic localization of PQS in *E. coli* [24]. Notably, the specific motifs PQS1 and PQS2 are predominantly located within intergenic regions or immediately upstream of the genes in 98% of the analyzed cases.

### 3.5 Evaluation of G4 formation by PQS1 and PQS2 sequences in vitro

Based on the identified conserved sequences PQS1 and PQS2, model single-stranded oligonucleotides were constructed to check G4 formation via CD spectroscopy (Table 1). Since these oligonucleotides were intended to be used later for integration into a reporter plasmid, the corresponding flanking sequences were added. As a control, an oligonucleotide that is not capable of forming G4 but is similar in GC content to the studied ones (No_G4) was used. Additionally, a sequence well-described in the literature was used as a positive control; it occurs at a distance of about 500 bp “upstream” of the *pilE* promoter in *N. gonorrhoeae* and forms a stable parallel G4, the formation of which is critical for the antigenic variation process of type IV pili in *N. gonorrhoeae* [25].

According to the results of RNAFold and OligoAnalyzer, the probabilities of oligonucleotides HPGQ1, HPGQ2, and pilE_G4 to fold into G4s are very high, compared to hairpin or self-dimer structures. The free energies of these G4s are -12.99, -13.33, and -28.80 kcal/mol for HPGQ1, HPGQ2, and pilE_G4, respectively. No_G4 was expected not to form a G4 structure. For all of these oligonucleotides, the free energies of potential intra- and inter-molecular duplex structures were too low compared to those of the G4 structures (Supplementary Fig. 1A-H and Table 3).

Compared to pilE_G4, the oligonucleotides HPGQ1 and HPGQ2 exhibited lower CD intensities at 265 nm, without a well-defined spectral profile (Fig. 1A). This line shape may indicate the presence of a mixture of parallel and antiparallel G4-structures, as previously reported by Kaplan et al. [24]. To assess the possible shift between conformers, CD spectra were recorded in the presence of 10 mM magnesium chloride (MgCl_2_). Among the various G4 configurations, those with an antiparallel arrangement exhibit the lowest stability [26]. Consequently, the antiparallel conformation was hypothesized to be disrupted in the presence of Mg^2+^. Disruption of G4 structure occurs due to lack of coordination capability of Mg^2+^ and disruption of Hoogsteen bonds [27, 28]. Upon the addition of MgCl_2_, the spectral maxima shifted from 270–280 nm to 265 nm. This shift indicates the disruption of the less stable antiparallel configuration, leaving exclusively the parallel G4 conformation. These results confirm that HPGQ1 and HPGQ2 adopt a mix of G4s with parallel and antiparallel topology.

**Fig. 1.**
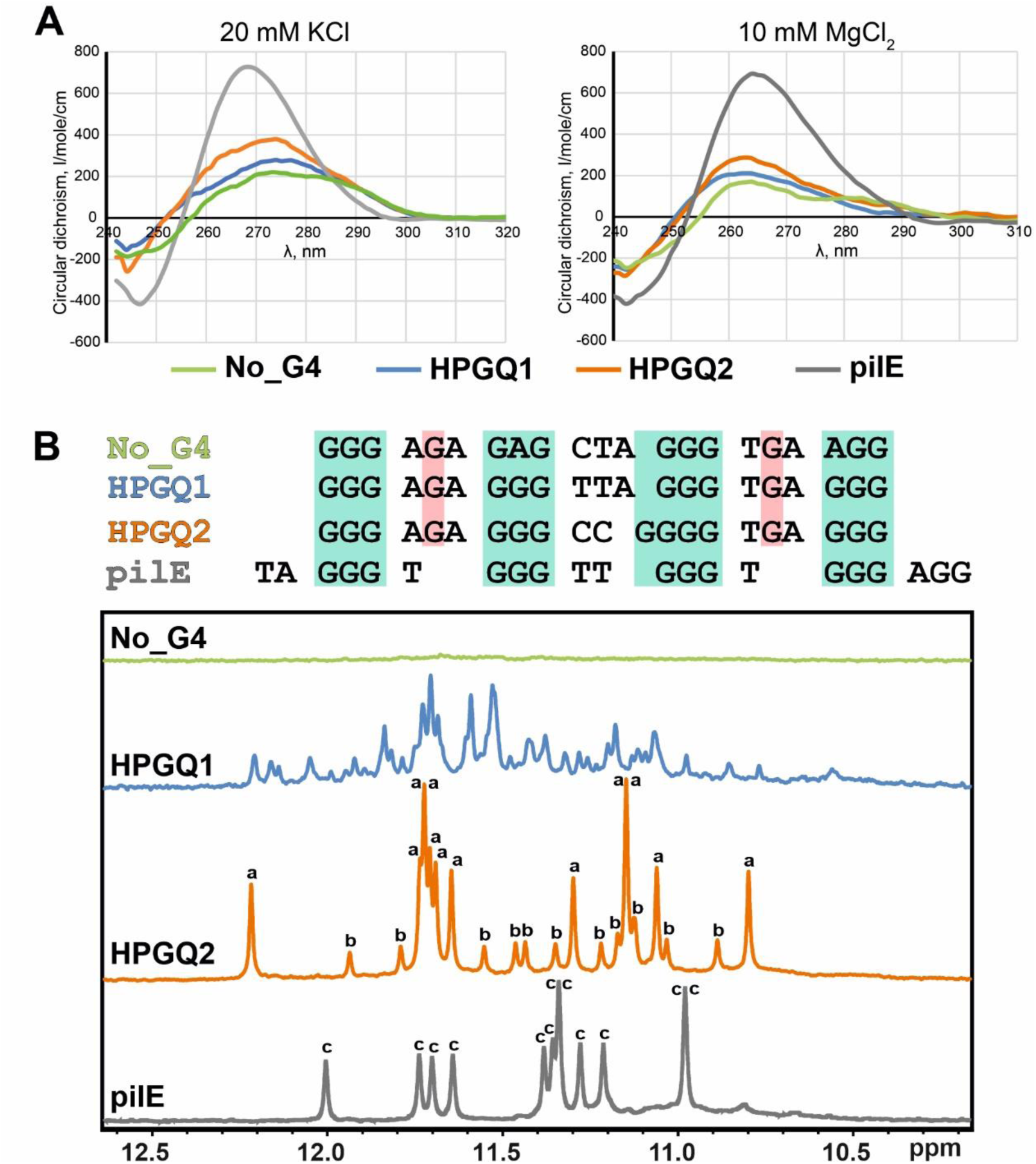
G4 formation by PQS1 and PQS2 sequences *in vitro*. (A) CD spectra for the studied oligonucleotides HPGQ1 (blue line), HPGQ2 (orange line), pilE_G4 (gray line), and No_G4 (green line), recorded in an 8 mM potassium-phosphate buffer in the presence of 20 mM KCl or10 mM MgCl_2_.(B) DNA sequences selected for the NMR experiments. G-tracts and isolated guanines within loops are highlighted with cyan and pink, respectively. The imino proton region of 1D 1H spectra of No_G4, HPGQ1, HPGQ2 and pilE_G4 sequences. The upper two spectra (No_G4 and HPGQ1, green and blue, respectively) demonstrate the absence of a unique G4 structure, while the lower two (HPGQ2 and pilE_G4, orange and grey, respectively) reveal clear G4 folds indicated by letters a, b, and c.

The *T_m_* for each single-stranded DNA was determined by CD melting assay. As expected, pilE_G4 forms the most stable G4 with a *T_m_* of 69°C [25]. No_G4 denatured when transitioning from 25°C to 30°C, and its *T_m_* could not be determined. The oligonucleotides HPGQ1 and HPGQ2 fold into G4 with *T_m_* of 39 and 51°C, respectively. CD melting profiles and melting curves are given in Supplementary materials (Supplementary Fig. 2A-C, 3).

To complement the general overview of G4 secondary structure and average topology obtained from CD experiments, further NMR analyses were carried out.

### 3.6 NMR Spectroscopic Analysis of Oligonucleotide G-Quadruplex Conformational Polymorphism

Analysis of the NMR spectra confirmed that HPGQ1 and HPGQ2 form multiple G4 conformers. The spectra show that loop composition as well as length govern the stability of G4s, however, the effects of the former remain highly sequence-dependent [29, 30]. Loops with isolated guanines (e.g., AGA, TGA, Fig. 1B) between classical G-tracts can only be considered conjectural before thorough structural analysis since the possibility of bulge formation cannot be ruled out [31]. NMR spectra acquired at physiological conditions indicate the presence of G4 species. Consistent with expectations, the HPGQ1, HPGQ2, and pilE_G4 sequences display the distinctive imino proton signals of G4s in the 10–12 ppm region. In contrast, the control sequence, in which the second and fourth G-tracts undergo G→A substitutions, shows no sign of G4 formation.

HPGQ1 gives rise to a complex mixture of polymorphic species, while HPGQ2 likely exists in two competing, slowly exchanging (on the NMR timescale) three-tetrad topological isomers in a 3:1 to 4:1 ratio. A set of imino resonances corresponding to each isomer is indicated in Fig. 1B, with the major isomer labeled HPGQ2 a and the minor isomer labeled HPGQ2 b. The highly polymorphic nature observed for HPGQ1 is likely driven by kinetic traps created by these isolated guanines. Note that, despite possessing an additional contribution to potential structural polymorphism, namely a four-residue G-tract, HPGQ2 gives rise to a much narrower conformational space than HPGQ1. Finally, the pilE_G4 sequence folds into a single three-tetrad, monomolecular species (pilE_G4 c), in agreement with the literature data [25].

### 3.7 Assessment of the impact of introducing identified G4-prone sequences on expression using a dual-reporter assay in E. coli

Following the identification of highly conserved PQSs in bacteria and the *in vitro* validation of their ability to adopt G4s, the next objective was to evaluate G4 functionality under physiological cellular conditions. To achieve this, dual-fluorescent reporter constructs expressing RFP and Cerulean were developed, utilizing an approach analogous to that previously described for the *hTERT* promoter [12]. This system allows us to monitor the expression of a gene of interest, Cerulean, relative to RFP fluorescence. RFP serves as an internal control in this experiment. If the G4 interferes with gene expression, we expect Cerulean production to decrease, leading to a lower relative fluorescence signal compared to a control reporter plasmid that lacks the G4 sequence. By employing this reporter framework, constructs harboring either HPGQ1 or HPGQ2, alongside the *RFP* and *Cerulean* genes, were generated. The No_G4 and pilE_G4 sequences served as negative and positive controls, respectively. Consequently, four distinct reporter constructs were established: pHPGQ1, pHPGQ2, pNo_G4, and pPilE_G4 (Table 2). The parental, insert-free pRFPCER plasmid was utilized as an additional baseline control.

To validate G4 functionality, we evaluated the relative fluorescence of *E. coli* cells harboring different reporter constructs (Fig. 2). Cells transformed with the reporter construct pHPGQ1 exhibited a fluorescent signal comparable to that of the control construct pRFPCER, which lacks the putative G4-forming sequence. Conversely, cells carrying pHPGQ2 displayed a significantly reduced fluorescence signal, mirroring the levels observed in cells with the pPilE_G4 reporter construct. These findings correlate with the higher *T_m_* determined for the PilE_G4 and HPGQ2 G4 structures compared to HPGQ1 (69°C and 51°C vs. 39°C, respectively). Furthermore, cells containing the pNo_G4 control demonstrated an approximately twofold higher signal than those harboring the pHPGQ2 and pPilE_G4 constructs. Taken together, these data demonstrate that only the HPGQ2 insert noticeably modulates reporter system expression. However, the possibility of a sequence-dependent effect cannot be excluded. This effect is comparable to the positive control, suggesting that HPGQ2 is able to fold into stable G4 under physiological conditions.

**Fig. 2.**
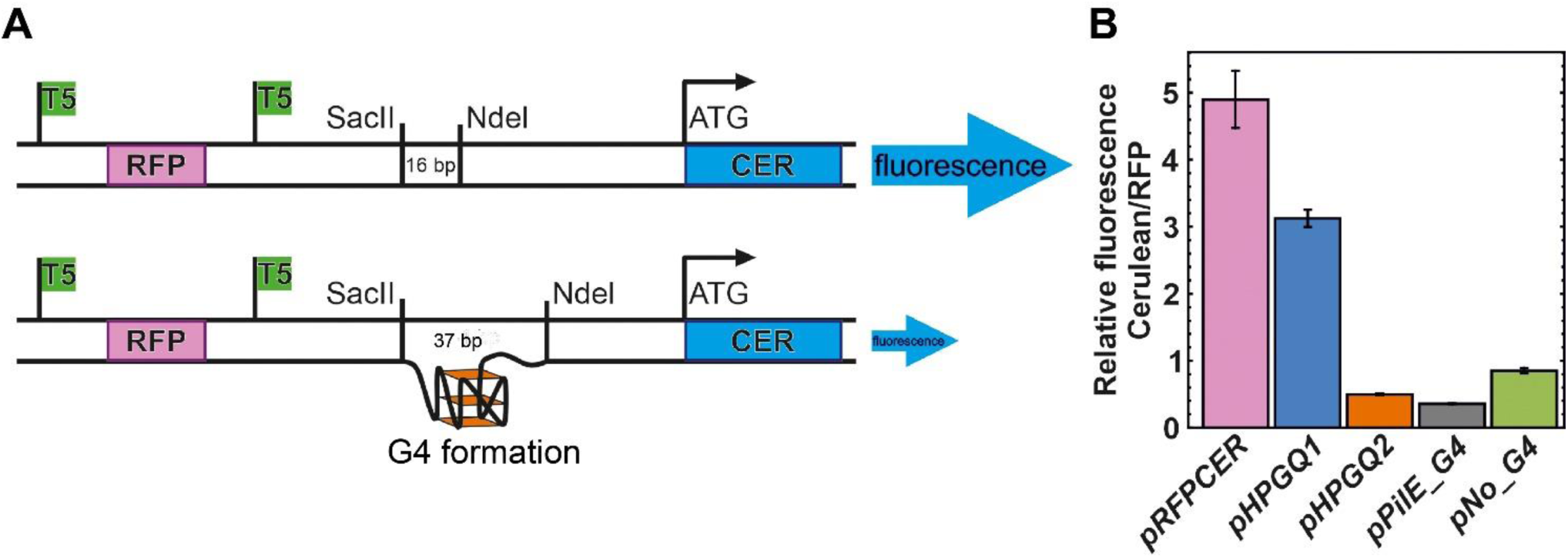
Dual-reporter assay. Scheme of reporter constructs (A) and relative fluorescence of Cerulean/RFP in *E. coli* cells with these constructs (B). n = 5, P = 0.95.

### 3.8 Formation of E. coli G4s in plasmid constructs

To confirm G4 formation in the obtained plasmid constructs, we performed a polymerase stop assay. This method is based on the ability of G4 structures to hinder *Taq*-polymerase progression along the DNA template, resulting in the formation of shorter DNA fragments. These fragments can be detected by polyacrylamide gel electrophoresis. To promote G4 formation and improve its stability under PCR conditions, KCl was added to the reaction mixture to a final concentration of 100 mM.

Under the conditions used, the expected PCR product length was approximately 76 nt. To further stabilize G4 structures in the pHPGQ1 and pHPGQ2 constructs and enhance polymerase stalling, the G4-stabilizing ligand TMPyP4 was added at concentrations of 1 and 10 μM. Fig. 3 shows the electrophoretic patterns of the resulting PCR products. A clear band was observed for pPilE_G4. Bands corresponding to pHPGQ1 and pHPGQ2 were also detected both in the absence and presence of TMPyP4 at 1 μM. However, no bands were observed in the pHPGQ1, pHPGQ2, or pNo_G4 lanes when TMPyP4 was added at 10 μM.

**Fig. 3.**
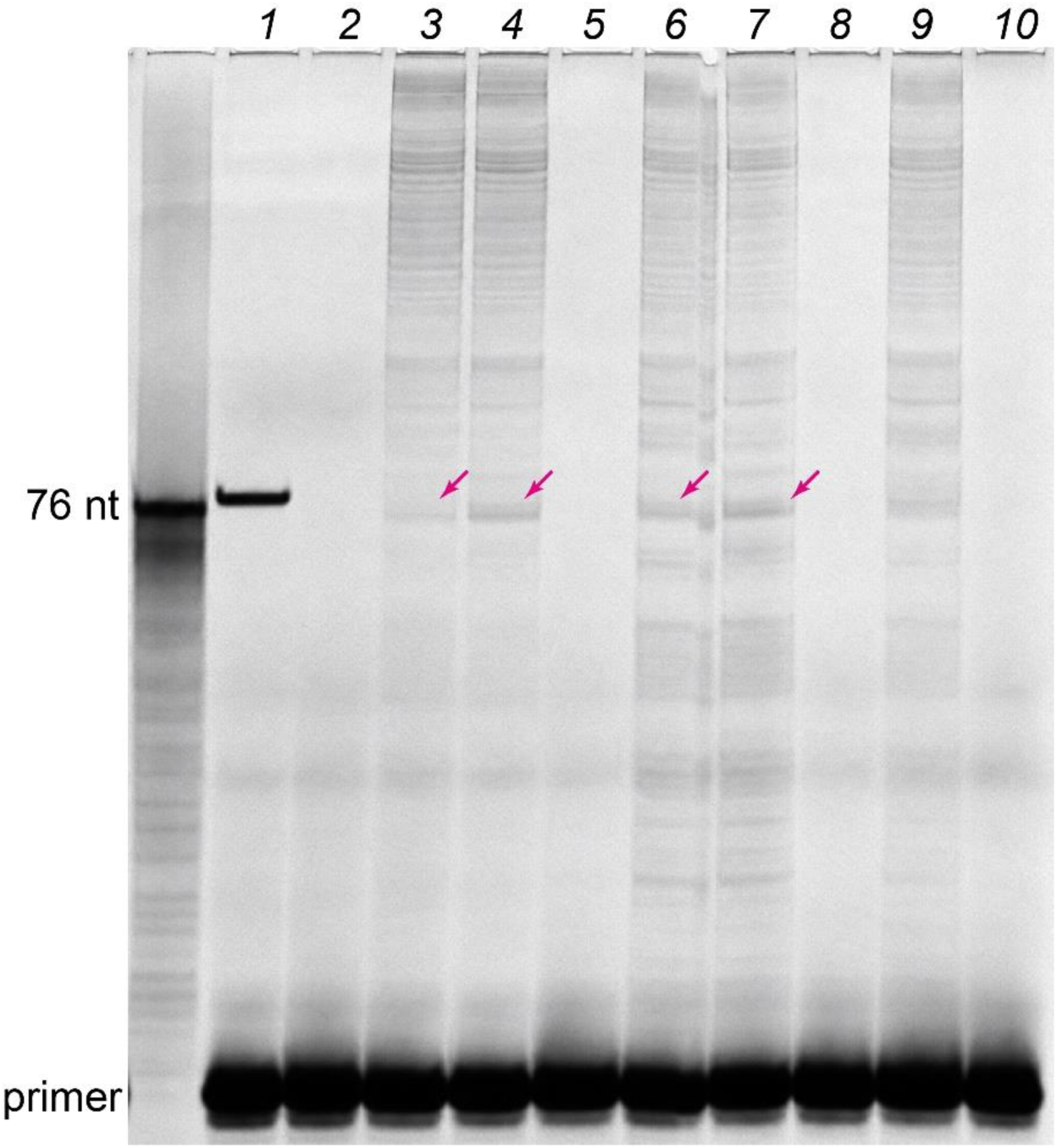
PCR products separation assay using polyacrylamide gel electrophoresis. pPilE_G4 (lanes *1*, *2*), pHPGQ1 (*3-5*), pHPGQ2 (*6-8*) and pNo_G4 (*9-10*) were used as templates for *Taq*-polymerase in the absence (1, 3, 6) or in the presence of TMPyP4 (lanes *4, 7, 9* and *2*, *5*, *8*, *10*, respectively for 1 and 10 µM). Red arrows indicate on PCR product band left by *Taq*-polymerase on pHPGQ1 (lanes *3*, *4*) and pHPGQ2 (lanes *6*, *7*) templates. Primer and 76 nt control bands are presented.

These results suggest that the G4 structure in pPilE_G4 forms readily, consistent with previously reported structural data obtained using oligonucleotides. In contrast, the weak bands observed for pHPGQ1 and pHPGQ2, both in the presence and absence of TMPyP4, suggest that these G4 structures cause less pronounced stalling of *Taq* polymerase. This may indicate that, in the context of double-stranded DNA, the HPGQ1 and HPGQ2 G4 structures are less stable than the G4 structure derived from *pilE*.

### 3.9 Estimation of PQS influence on E. coli genes RNA synthesis

To determine the effect of G4s on the transcription of the genes responsible for bacterial adaptation to environmental conditions, genes were selected for which the PQS1 and PQS2 motifs were detected in their closest upstream regions (about 200 bp upstream to start codon). The list of the genes and the functions of corresponding proteins are shown in Table 5. The positions of the genes and corresponding PQSs in the genome are shown in the Supplementary Table 3.

**Table 5.** Genes selected during the bioinformatic analysis.

| Motif number | Gene | Function | Does motif G4 occur in the homologs of other bacteria? |
|---|---|---|---|
| PQS1, PQS2 | *mrcB* | Cell wall synthesis | Yes, *Shigella* and *Enterobacter* |
| PQS1, PQS2 | *trmL* | tRNA anticodon loop 2'-O-methylation | Yes, *Shigella* |
| PQS1 | *fepB* | The iron digestion in the form of a Fe<sup>3+</sup>-enterobactin complex | Yes, *Shigella sonnei* |
| PQS1 | *sstT* | Transport of L-serine and L-threonine into the cell | Yes, *Enterobacter* |
| PQS1 | *pstB* | Phosphate transport | No |
| PQS2 | *xynR* | Xylulose catabolism genes transcription regulation | Yes, *Enterobacter cloacae* |
| PQS2 | *ygfF* | The exact function has not been established; responsible for *E. coli* pathogenicity [32] | No |

The model organism selected was *E. coli* JW5503. This strain is not pathogenic and deficient for *tolC* gene, which is responsible for the synthesis of an efflux channel that allows bacteria to remove various substances from the cell. This makes the cell more permeable to low-molecular compounds, which is convenient for testing the effects of various G4 ligands [13].

To evaluate the cellular effects of G4 ligand, RT-qPCR analysis was performed on *E. coli* cultures grown in the presence or absence of 10 μM TMPyP4. Preliminary screening with a proprietary reporter system developed in-house demonstrated that TMPyP4 possessed the most favorable properties. Specifically, TMPyP4 demonstrated higher binding affinity to G4 than PhenDC3 and exhibited no detectable cytotoxicity in contrast to the toxic effects observed with BRACO19 [12].

Among the seven genes investigated, *mrcB* and *sstT* exhibited the highest basal transcription levels in *E. coli* (Fig. 4). Treatment with TMPyP4 markedly suppressed the transcription of both genes, resulting in a 93-fold and 17-fold reduction in *mrcB* and *sstT* mRNA levels, respectively. This pronounced downregulation suggests that TMPyP4 affects functional DNA G4s located within these genes’ upstream regions that take part in mRNA synthesis regulation. Furthermore, TMPyP4 moderately repressed the transcription of *trmL*, *fepB*, *pstB*, and *ygfF* by 4.5-, 4.7-, 8.4-, and 10.0-fold, respectively, although these genes displayed low baseline expression levels. In contrast, the transcription of *xynR* remained unaffected, showing no statistically significant difference in mRNA abundance upon TMPyP4 treatment.

**Fig. 4.**
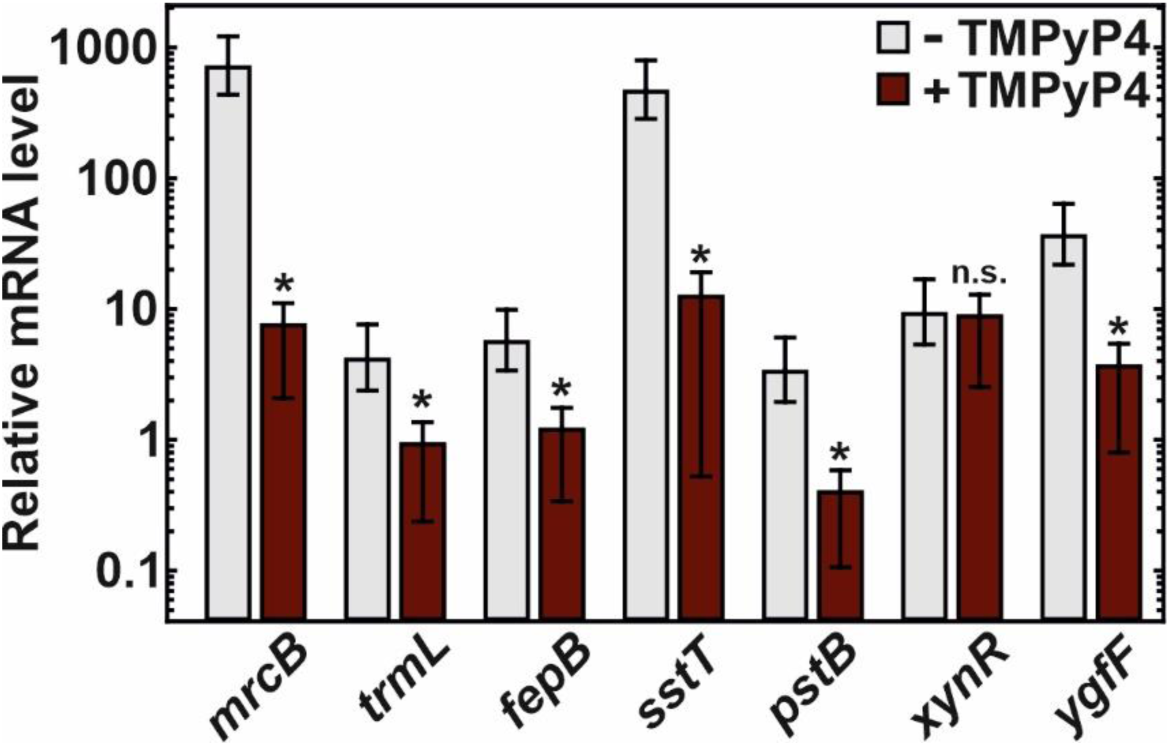
Relative mRNA expression levels in *E. coli* JW5503. *E. coli tolC* mutants cultured in the absence (ice blue bars) and presence (burgundy bars) of TMPyP4, determined via qPCR. p-values were calculated using ANOVA. * - p < 0.05, n.s - not significant, p > 0.05. Each mRNA estimation was carried out in 2 biological and 4 technical replicates.

Interestingly, while there is no definitive evidence that HPGQ1 forms a G4, genes containing an upstream PQS1 sequence showed a significant response upon the addition of TMPyP4.

Thus, the effect of the G4 ligand TMPyP4 on the transcription of genes selected based on the presence of the PQS in their closest upstream regions, which is conserved among enterobacteria, has been analyzed. Genes *mrcB* and *sstT* are widely represented in *E. coli*, and their transcription is strongly suppressed upon the addition of TMPyP4.

## 4. Discussion

Previously, 52 PQSs were identified in the *E. coli* genome. Among these, PQS2 motifs are frequently found before and between genes in *E. coli* operons responsible for cell wall synthesis and the response to oxidative stress [5, 24]. It is possible that G4 formation affects the regulation of transcription of such genes, but the research is limited to bioinformatic analysis. The two conserved motifs for *E. coli* identified in the study by Kaplan et al. [24] coincide with the PQS1 and PQS2 motifs identified here. In this study, we have shown that the prevalence of these motifs is much broader: they are conserved in representatives of the genus *Enterobacter* and are characteristic of the genomes of other bacteria in the *Enterobacteriaceae* family.

It should be noted that, given comparable genome sizes (from 4.5 to 6 million bp) and similar GC content (50– 58%, Table 1), bacteria of the genus *Enterobacter* exhibit, on average, several times more PQSs compared to other bacteria in the *Enterobacteriaceae* family (Table 1). This may indicate a specific biological role of such PQSs in the life processes of representatives of the genus *Enterobacter*: G4s can influence the expression of nearby genes, including those responsible for adaptation to stressful conditions. By exposing bacterial cells to G4-stabilizing or -destabilizing ligands, it is possible to achieve changes in the expression of vital genes, which may increase the effectiveness of antibiotic therapy.

PQSs in the genome of *Klebsiella pneumoniae* were analyzed previously [33]. Among the 6 PQSs found, the authors also discussed the PQS1 and PQS2 motifs that we identified. It is worth noting that 5 out of the 6 G4 motifs studied in their work also contain the consensus sequence we proposed: GGGAGAGGGNNNGGGTGAGGG. The authors demonstrated the possibility of G4 formation by these sequences in vitro, mainly in the presence of BRACO19.

As far as we know from the literature, no conserved and/or functionally significant PQS with the consensus sequence GGGAGAGGGNNNGGGTGAGGG have been found in bacteria that do not belong to the *Enterobacteriaceae* family. However, conserved PQSs were studied in the genome of *Helicobacter pylori* [34], *Mycobacterium tuberculosis* [35], *Streptococcus pneumoniae* [36]. This consensus sequence is also not characteristic of PQSs identified in the promoter regions of the genome of *Deinococcus radiodurans* [37] and *Paracoccus denitrificans* [38].

The other well-known G-rich sequence from *Neisseria gonorrhoeae*, which is necessary for pilin antigenic variation [39] contains single- and double-nucleotide loops. Thus, studying the role of the conserved motifs PQS1 and PQS2 in representatives of the genus *Enterobacter* and other bacteria of the *Enterobacteriaceae* family is an urgent practical task, the solution of which may make it possible to directly influence the gene expression of these bacteria and control their viability.

In this context, we verified the ability to form G4s *in vitro*. Using CD and NMR experiments, we obtained internally consistent data: G4s from both PQS1 and PQS2 represent a mix of conformers. Parallel G4 structures are more prevalent due to higher thermodynamic stability. However, hybrid topologies do form *in vivo*, for example, G4s in human gene promoter regions of *KRAS* [40] and *BCL-2* [41] or G4 from the open reading frame of *hsdS Streptococcus pneumoniae* [36].

Due to insufficient data, it is not yet possible to distinguish the differences in the regulation of gene expression between parallel, hybrid or antiparallel topologies. Studies are mainly limited to comparing different topologies *in vitro*.

Further cellular experiments required the creation of G4-based reporter constructs from PQS1 and PQS2. Similar reporter constructs were used earlier in our research group on analyzing the formation of the central G4 of the *hTERT* gene promoter region [12]. In this study, reporter constructs containing a fragment of the *hTERT* promoter region with driver mutations at positions 228 and 250 were obtained. The possibility of the selected G4s to exist in the context of a double helix in the obtained plasmids was demonstrated, as well as the effect of a fragment of the *hTERT* promoter region PQS on the synthesis of mRNA of the Cerulean reporter gene. It was shown that the amount of mRNA for each of the constructs correlates with the level of relative fluorescence of Cerulean/RFP. The amount of mRNA gives data about transcription events, whereas relative fluorescence of Cerulean/RFP refers to the totality of transcription and translation ones. This meant that Cerulean gene expression regulation occurred on the transcription level. It has been established that the level of Cerulean/RFP in cells is lower the more stable the G4 in the insertion is. It has been shown that low-molecular ligands, BRACO19 and TMPyP4, are capable of stabilizing the central G4 of *hTERT* gene promoter region. This is evidenced by a decrease in the relative fluorescence values of Cerulean/RFP. Thus, the reporter system we have proposed can be used to assess the stability of G4s, with addition of specific G4 ligands if necessary.

The observed relative fluorescence of Cerulean/RFP is generally consistent with the results obtained earlier — the more stable the G4 is formed, the lower the relative fluorescence. As expected, the pHPGQ2 and pPilE_G4 constructs demonstrate a low level of relative fluorescence. The level of relative fluorescence in cells with pHPGQ1 is 40% lower than in cells with pRFPCER, but significantly higher than in cells with pHPGQ2. It is noteworthy that cells with the pNo_G4 construct exhibit fluorescence at a level slightly lower than that of cells with pHPGQ2 and pPilE_G4. Perhaps the No_G4 sequence is capable of forming an alternative G4-structure since it gives 76 nt PCR product upon the addition of TMPyP4 (Fig. 3). Thus, the data on the fluorescence of cells containing reporter constructs are consistent with the NMR and CD melting data.

The electropherograms obtained in the polymerase stop assay demonstrate a clear correlation between the accumulation of PCR product and G4s thermodynamic stability in duplex context. It can be assumed that, since HPGQ1 and HPGQ2, as already noted, form a mix of conformers and have low melting temperatures, while pilE_G4, on the contrary, has a parallel structure and a high melting temperature, the first two are simply unable to form stable G4 under the conditions of polymerase stop assay. Notably, one could also observe the band in the No_G4 lane as it was mentioned above [42].

The addition of KCl to the reaction mixture does not lead to G4 formation in the cases of pNo_G4, pHPGQ1 and pHPGQ2. On the contrary, pPilE_G4 leaves a noticeable band as was expected considering the CD-melting experiment. The addition of TMPyP4 (1 µM) to the reaction mixture yields the 76 nt PCR product indicating G4 stabilization. However, in all cases in the presence of a high concentration of TMPyP4 (10 µM), no PCR products were observed. Perhaps a high concentration of TMPyP4 simply inhibits the PCR machinery. Polymerase stop assay shows negligible influence of DNA supercoiling on HPGQ1 and HPGQ2 stability. Thus, these G4-structures need more favorable factors to emerge. G4-binding ligands optimal for regulating HPGQ1 and HPGQ2 stability are still to be found.

To assess the involvement of G4 from PQS1 and PQS2 in the regulation of the synthesis of 7 selected genes, RT-qPCR was performed on RNA from *E. coli* JW5500 cells. RNA synthesis decreased in 6 out of 7 cases in presence of TMPyP4. It is worth noting that the synthesis of 5 genes — *trmL*, *fepB*, *pstB*, *xynR*, and *ygfF* — was already at a fairly low level. The *trmL* gene encodes an enzyme that methylates tRNA at the 2’-O position of the sugar-phosphate backbone of uridine and cytidine. The product of this gene may facilitate the exclusion of tRNA without the necessary modifications from the tRNA maturation process [43]. The product of the *fepB* gene is enterobactin, which regulates iron uptake by the cell. The product of the *pstB* gene is the ATP-binding domain of an ABC transporter that transports inorganic phosphate across the membrane. Mutations in the *pstB* gene lead to a complete loss of phosphate transport ability [44]. The product of the *xynR* gene encodes a repressor from an operon that regulates xylose uptake [45]. The exact function of the *ygfF* gene has not been established, but it is associated with the pathogenicity of *E. coli* [32]. Thus, the low synthesis of RNA from these genes may be due to favorable growth conditions and the absence of stimulating factors in the form of iron ions, phosphate, or xylose. A possibly insignificant decrease in *xynR* RNA synthesis may also occur due to the lack of reasons for the operation of this gene. Whether G4s of these genes are involved in regulating the response to changing environmental conditions is to be determined.

The synthesis of *mrcB* and *sstT* RNAs is significantly reduced under the influence of TMPyP4. Given that the product of *mrcB* gene is the penicillin-binding protein (PBP1b), which is involved in the synthesis of the cell wall in enterobacteria, and *sstT gene* encodes a transport protein responsible for the uptake of L-serine and L-threonine into the cell, these genes may be co-regulated, since D-serine also participates in the construction of the cell wall after racemase acts on L-serine.

Currently, there are ligands capable of specifically binding a G4 structure of a specific topology [46]; however, it is not possible to target the structure near a specific gene. To enhance the selectivity of G4 ligands, their conjugates with oligonucleotides have been proposed, ensuring that the ligand binds to the G4 structure only in regions of the genome capable of complementary interaction with the “guiding” (guide) DNA [47]. Thus, the use of such G4 ligand conjugates with guide DNA may make it possible to specifically affect the stability of certain G4-structures in the bacterial genome and, consequently, influence the viability of the microorganism.

The development of therapeutic agents aimed at stabilizing/destabilizing conserved G4 structures has already become a promising direction for creating a new type of antibacterial drugs. In our previous study, we demonstrated the stabilization of the central G4 of the *hTERT* gene promoter region by the ligands TMPyP4 and BRACO19. The study was conducted on *E. coli* JW 5503 cells to exclude eukaryotic factors influence on structure formation [12]. Currently, there are studies demonstrating an increase in the effectiveness of antibiotics in the presence of G4-binding ligands [48, 49]. However, experimental data on the role of G4 in the adaptation of bacteria to environmental conditions is still scarce. Our current study shows that the addition of TMPyP4 to *E. coli* cells alters the expression of target genes and provides the basis for new antibacterial therapy.

Finally, one could suggest further investigation of the influence of the *mrcB* and *sstT* genes as a potential new approach to combat pathogenic enterobacteria. These genes have a unique synthesis and are less dependent on environmental conditions than other genes studied. Presumably, this could be achieved through the use of G4-binding ligands specific to this task.

## 5. Conclusions

In this study, we searched for G-rich motifs in the genomes of pathogenic members of the *Enterobacteriaceae* family and identified a number of frequently occurring putative PQS. Analysis of 2,109 predicted PQS revealed that approximately 68% corresponded to the consensus sequence GGGAGAGGGNNNGGGTGAGGG, characterized by three-nucleotide loops. The most common variants were PQS1 and PQS2, which contain TTA and CCG loops, respectively, between the second and third G-tracts. Notably, the number of PQS identified in representatives of the genus *Enterobacter* was considerably higher than in the other bacterial species examined from the *Enterobacteriaceae* family.

Using *E. coli* as a model, we demonstrated that the G4-binding ligand TMPyP4 affected mRNA synthesis from 6 of the 7 target genes examined. The strongest effects were observed for *mrcB* and *sstT*.

We also demonstrated that PQS1 and PQS2 are capable of forming G4 structures. CD spectroscopy and NMR analysis consistently showed that these sequences differ in thermal stability and form mixtures of G4 conformers. Furthermore, cellular experiments provided evidence that the PQS2 sequence can form a G4 under cellular conditions. These findings confirm that the identified sequences are capable of adopting G4s under the conditions examined.

The high conservation of PQS1 and PQS2, their predominant location in intergenic regions, and their ability to form G4s suggest that they may act as regulatory elements in bacterial genomes. In particular, G4 formation may influence the expression of genes involved in bacterial adaptation to changing environmental conditions. Our findings provide a basis for further investigation of the role of individual G4s in the regulation of bacterial gene expression, including processes associated with adaptation and resistance to antibacterial therapy.

Overall, this study expands our understanding of the distribution and structural properties of G4s in bacteria of the *Enterobacteriaceae* family.

## Abbreviations

G4: G-quadruplex
PQS: putative G-quadruplex sequence
HPGQ: high probability G-quadruplex
(m)RNA: (messenger) ribonucleic acid
DNA: deoxyribonucleic acid
CD: circular dichroism
*Т_m_*: melting temperature
NMR: nuclear magnetic resonance
5’-UTR: 5’-untranslated region
RT-qPCR: quantitative reverse transcription polymerase chain reaction
PCR: polymerase chain reaction
BRACO19: N,N′-(9-(4-(Dimethylamino)phenylamino)acridine-3,6-diyl)bis(3-(pyrrolidin-1-yl)propanamide) hydrochloride
PhenDC3: 3,3′-[1,10-Phenanthroline-2,9-diylbis(carbonyl imino)]bis[1-methylquinolinium] 1,1,1-trifluoromethanesulfonate
TMPyP4: *meso*-5,10,15,20-tetrakis-(N-methyl-4-pyridyl)porphine.

## Availability of Data and Materials

The raw data supporting the conclusions of this article will be made available by the authors, without undue reservation.

## Ethics Approval and Consent to Participate

Not applicable

