## Supplementary material for "Conserved DNA Motifs Capable of Forming G-quadruplexes in Bacteria of the *Enterobacteriaceae* Family": Suplementary

**Table 1.  Primers used in this work.**

| Primer name | Sequence (5'→3') |
| --- | --- |
| mrcB_Fw | CTGGCGTAAAGCGAACGAAG |
| mrcB_Rev | CCGCTCTGACCGAGATACAC |
| trmL_Fw | AAGGTACACCTGCTCACAGC |
| trmL_Rev | CGACACCGCATTGGACAGAT |
| fepB_Fw | ACAGTGCCAATCTCTGGACG |
| fepB_Rev | ACCGGCGAACAGGAATAGTG |
| sstT_Fw | CTCTGGCCGCAGTAGTCTTC |
| sstT_Rev | CGCATCACTTCGACAATGCC |
| pstB_Fw | GCTTTTGGCGTTCGTCTGTT |
| pstB_Rev | TGCTGACCACCAGAGAGAGA |
| xynR_Fw | GCAAGGTGTTGATTGCCTGG |
| xynR_Rev | CTCGTTCTCTTCGCTGTCCA |
| ygfF_Fw | AAAACCTTACCGCAGAGCGA |
| ygfF_Rev | GGCCACCGAAGAGACATTGA |
| rrsA_Fw | GTTAATACCTTTGCTCATTGA |
| rrsA_Rev | ACCAGGGTATCTAATCCTGTT |

**Table 2. Positions of genes in the *E. coli* JW5503 genome and corresponding PQSs.**

| PQS name | Gene | Position of PQS (strand in relation to gene) | Position of gene’s start codon |
| --- | --- | --- | --- |
| PQS1 | *mrcB* | 161 085…161 105 (template strand) | 161 217 |
| PQS2 |  | 161 046…161 066 (coding strand) |  |
| PQS1 | *trmL* | 3 773 559…3 773 579 (template strand) | 3 773 745 |
| PQS2 |  | 3 773 665…3 773 685 (coding strand) |  |
| PQS1 | *fepB* | 620 415…620 435 (template strand) | 620 332 |
| PQS1 | *sstT* | 3 232 192…3 232 212 (template strand) | 3 232 473 |
| PQS1 | *pstB* | 3 901 039…3 901 059 (template strand) | 3 900 896 |

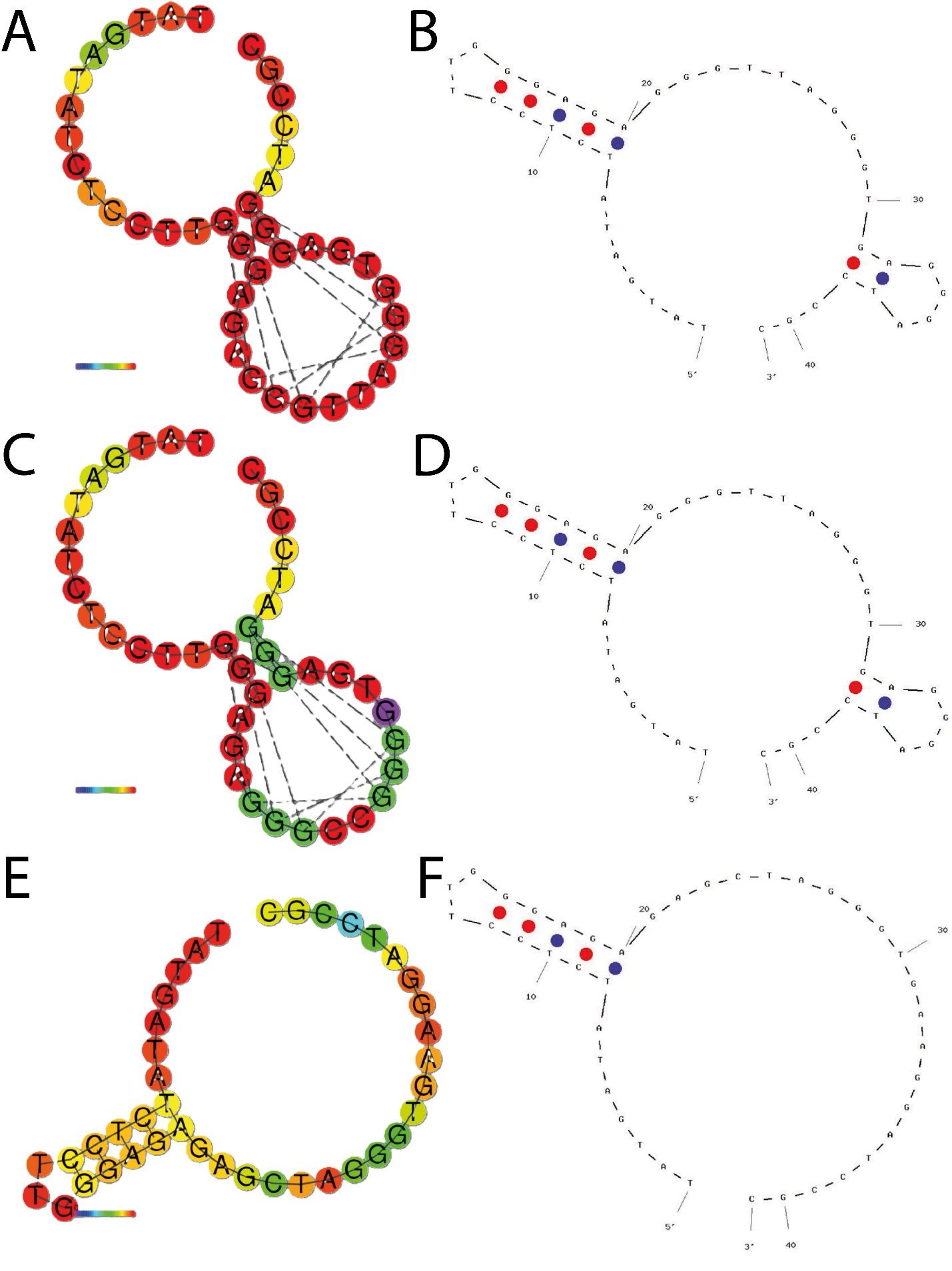

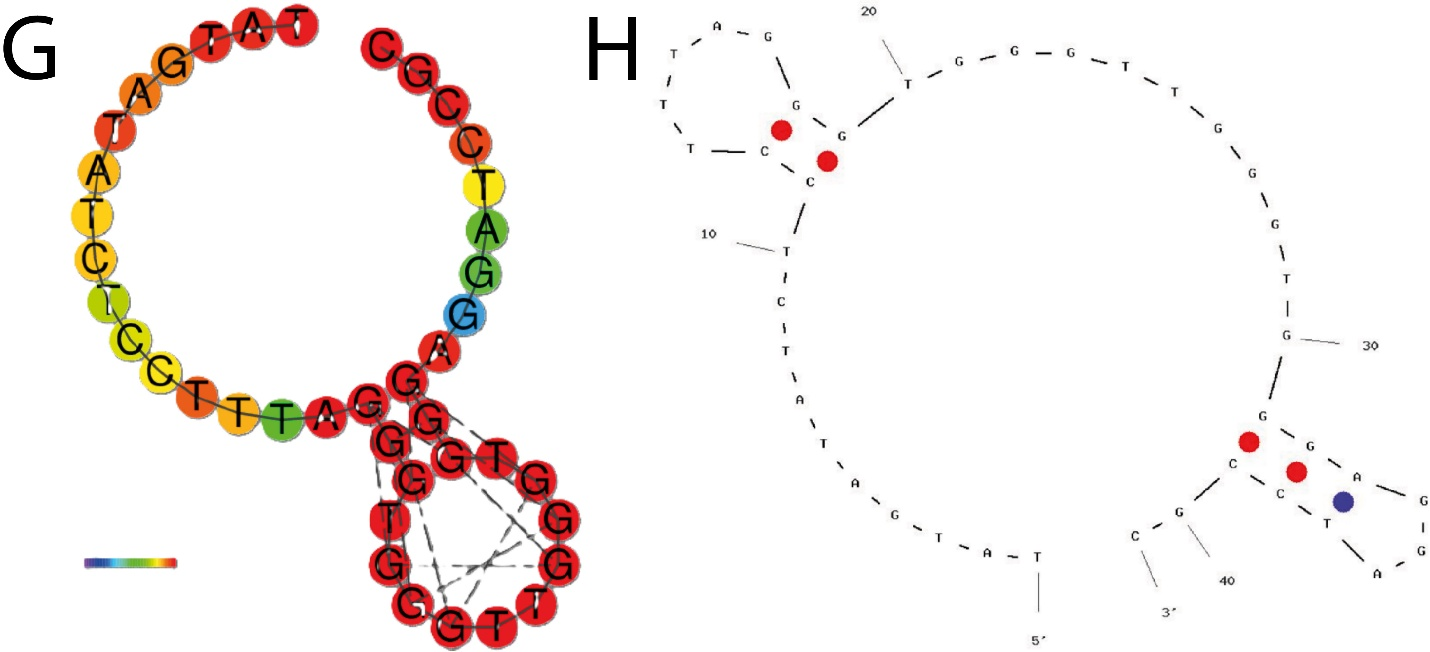

Fig. 1. G-rich oligonucleotides’ structural diagrams according to RNAfold and OligoAnalyzer. G4s of HPGQ1 (A), HPGQ2 (C), No_G4 (E), pilE_G4 (G) and hairpins of HPGQ1 (B), HPGQ2 (D), No_G4 (F), pilE_G4 (H).

**Table 3. Free energies of G-rich oligonucleotides’ possible structures according to RNAfold and OligoAnalyzer.**

| Oligonucleotide name | G4, kcal/mol | Hairpin, kcal/mol | Self-dimer, kcal/mol |
| --- | --- | --- | --- |
| HPGQ1 | −12.99 | −2.37 | −10.76 |
| HPGQ2 | −13.33 | −2.37 | −10.76 |
| No_G4 | (−4.13)* | −2.17 | −10.76 |
| pilE_G4 | −28.80 | −1.02 | −10.76 |

*The energy of the hairpin is indicated.

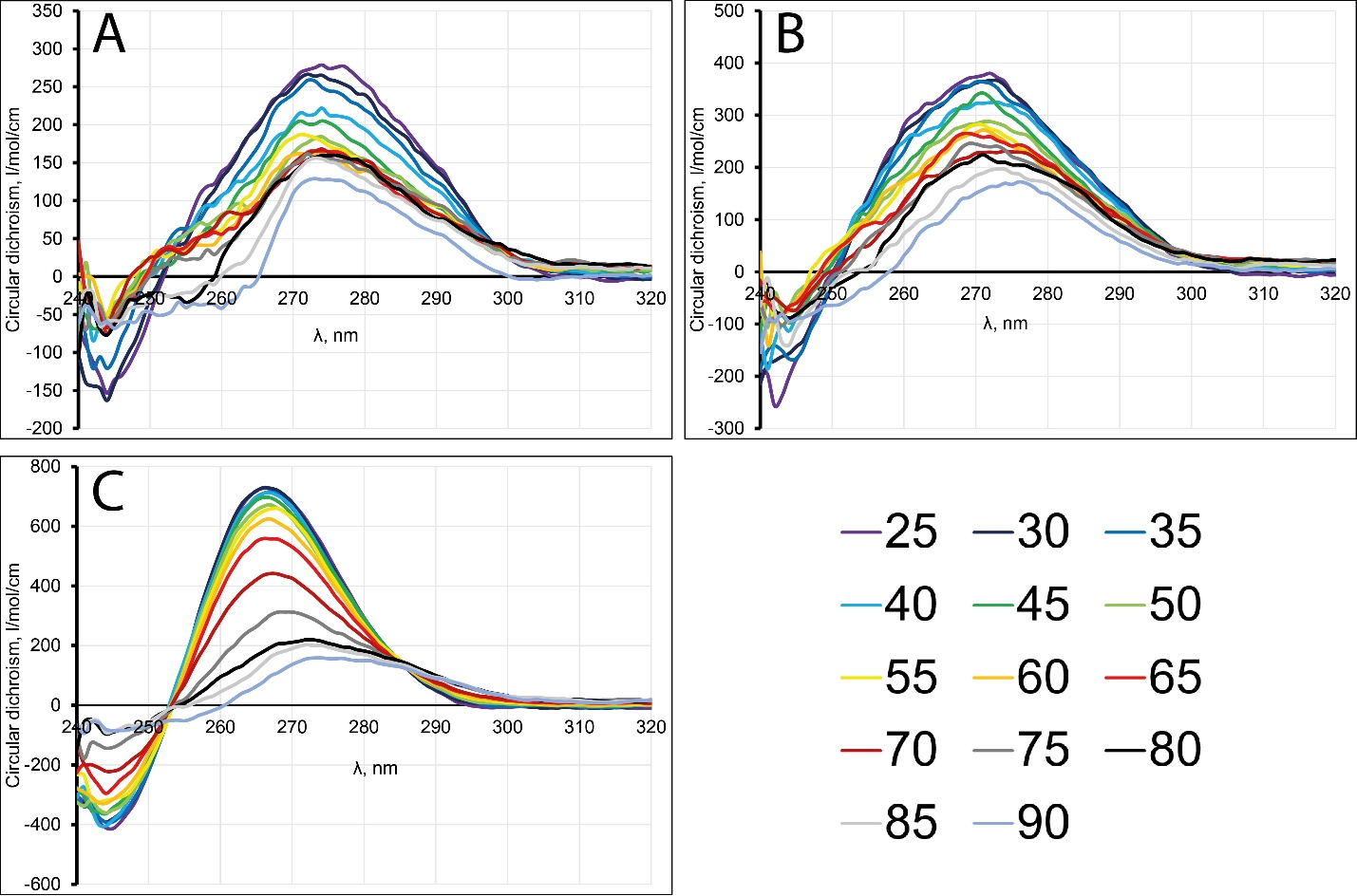

Fig. 2. CD-melting profiles of G-rich oligonucleotides. HPGQ1 (A), HPGQ2 (B), pilE_G4 (C).

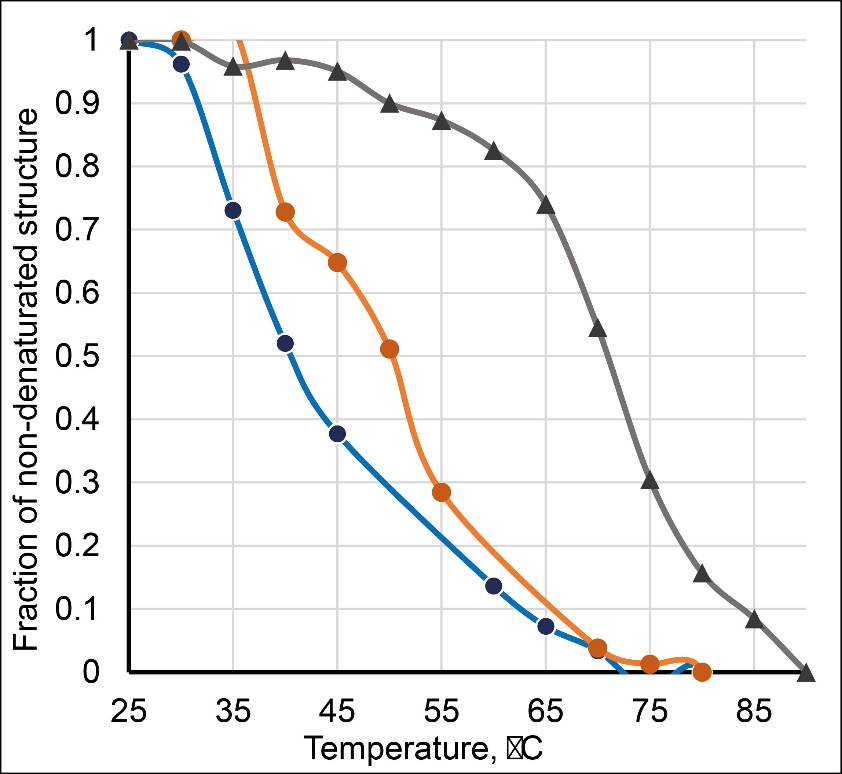

Fig. 3. Melting curves of G-rich oligonucleotides. HPGQ1 (blue line), HPGQ2 (orange line), pilE_G4 (gray line).
